# Microbiome Profiling and Plant Growth-Promoting Potential of Jojoba-Associated Bacteria: Implications for Sustainable Agriculture

**DOI:** 10.64898/2026.12.03.771010

**Authors:** Mustafa Elbakary, Hesham S. M. Soliman, Sameh H. Youseif, Sherif F. Hammad

## Abstract

Plant-associated bacteria from drought-adapted hosts may provide candidates for biological control and plant growth promotion. This study characterised bacterial communities associated with jojoba (*Simmondsia chinensis*) tissues and rhizosphere soil using V3–V4 16S rRNA amplicon sequencing and evaluated cultivable isolates in vitro. PICRUSt2 was used to infer community functional potential, while culture-dependent screening assessed chitinase production, antagonism toward three phytopathogenic fungi, siderophore production, indole-3-acetic acid (IAA) production, and phosphate solubilisation. Rhizosphere soil showed the highest taxonomic diversity and was dominated by Proteobacteria, whereas reads assigned to Cyanobacteria, particularly *Calothrix*, predominated in the analysed plant-tissue libraries. PICRUSt2 inferred 6,945 KEGG orthologues and broad metabolic categories; these predictions represent potential functions and not direct evidence of gene expression or pathway activity. Fifty-two bacterial and actinobacterial isolates were recovered. EJ-JLA2 had the highest chitinase enzyme index (9.0). *Enterobacter sp.* EJ-JFB12 showed the greatest inhibition of *Fusarium oxysporum* (26%) and strong in vitro plant growth-promoting traits, including siderophore production (69.1%), IAA production (161.5 µg mL−1 with tryptophan and 133.5 µg mL−1 without tryptophan), and phosphate solubilisation (22.5 µg mL−1). *Bacillus subtilis* EJ-JRA4 produced the greatest inhibition of *Alternaria alternata* (50.0%) and, together with *Bacillus amyloliquefaciens* EJ-JBA2, of *Rhizoctonia solani* (58.9%). Seven isolates were provisionally assigned to *Bacillus*, *Enterobacter*, *Psychrobacter*, or *Streptomyces* on the basis of partial 16S rRNA sequences and phylogenetic placement. The findings identify jojoba-associated isolates with promising in vitro traits, but species assignments, predicted functions, and agricultural efficacy require confirmation by higher-resolution genomic analyses and greenhouse or field experiments.

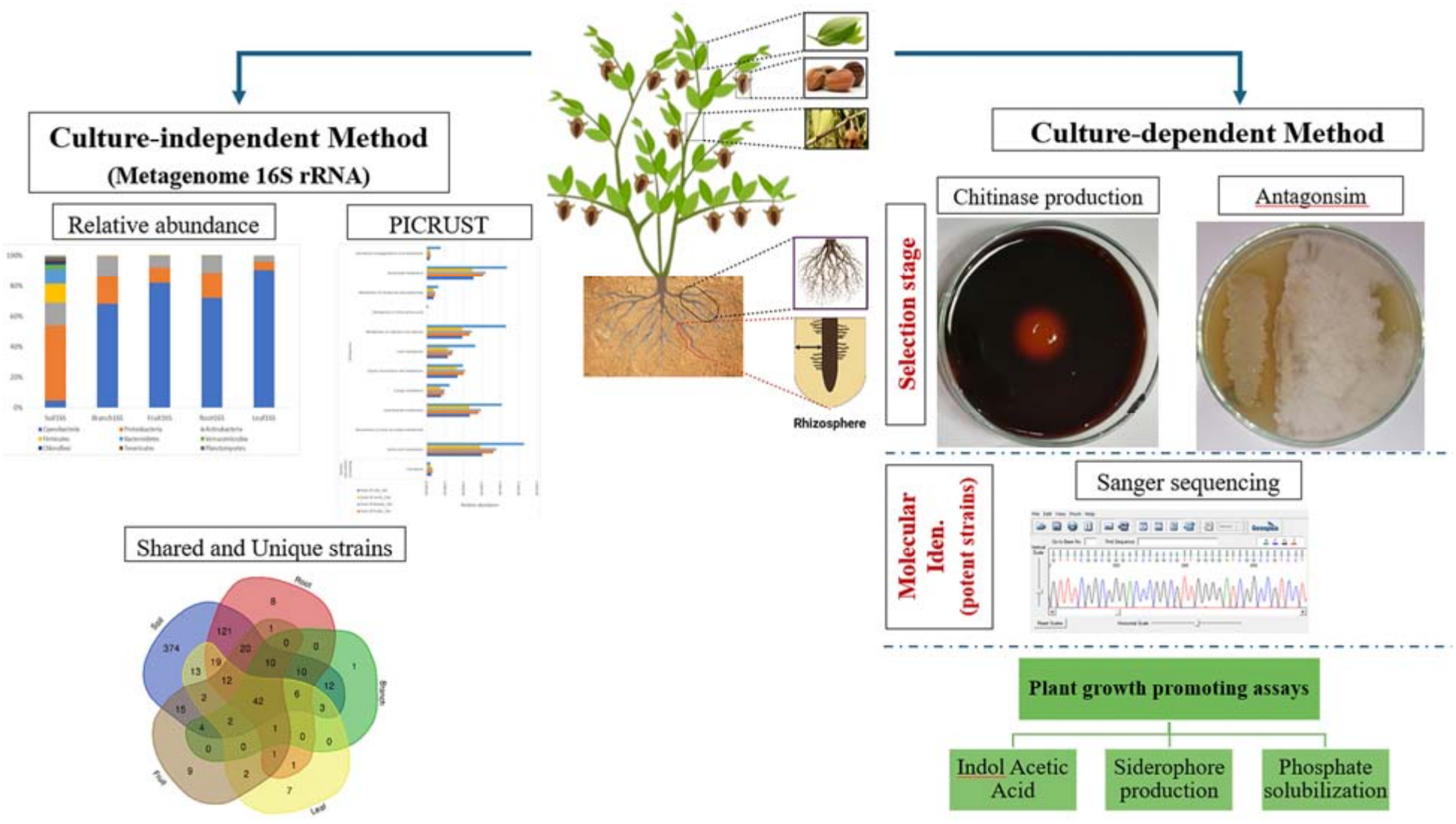

## Introduction

Plant-associated microorganisms can contribute to nutrient acquisition, growth regulation, and protection from phytopathogens, making them potential sources of biofertilisers and biological-control agents (Bonatelli et al. 2021; Lacava et al. 2022). These communities include endophytes that inhabit internal plant tissues and rhizosphere-associated microorganisms that colonise soil influenced by roots (Castellano-Hinojosa et al. 2023). Their composition varies with the host, plant compartment, soil, climate, and management practices (Dumack et al. 2021). Identifying beneficial microorganisms from plants adapted to resource-limited environments may therefore support more sustainable agricultural practices and reduce reliance on synthetic fertilisers and pesticides (Ortega Pérez et al. 2023; Fenta and Mekonnen 2024).

Jojoba (*Simmondsia chinensis*) is a perennial desert shrub with a deep root system and tolerance to water and temperature stress (Gao et al. 2019; Abobatta et al. 2024; Al-Dossary et al. 2024). Native to the Sonoran Desert, it is now cultivated in several arid and semi-arid regions, including Egypt (Brooks 1978; El-Mogy 1999; El-Baz et al. 2009). Its ability to persist in dry, nutrient-poor environments makes jojoba a relevant host for investigating microorganisms with stress-associated, nutrient-mobilising, or antagonistic traits. However, the contribution of its microbiome to plant performance has not been established experimentally and should not be inferred from community composition alone.

Plant growth-promoting bacteria can act through several mechanisms. IAA may influence root development and tissue elongation; siderophores bind iron and can alter its availability to plants and competing microorganisms; and phosphate-solubilising bacteria convert poorly available inorganic phosphate into forms that can be taken up by plants (Rawat et al. 2021; Timofeeva et al. 2022; Lata et al. 2024). Antagonism toward phytopathogens may involve antibiotics, cyclic lipopeptides, hydrolytic enzymes such as chitinases, nutrient and niche competition, mycoparasitism, quorum quenching, or induction of host defence responses (Pérez-Ramos et al. 2021; Shimizu et al. 2022; Rabari et al. 2023; Saberi Riseh et al. 2024; Roca et al. 2024). Because in vitro assays capture only selected mechanisms, candidate isolates require subsequent plant-based validation.

Culture-dependent and culture-independent methods provide complementary information. Amplicon sequencing can describe abundant and low-abundance community members that may not be recovered on standard media, whereas cultivation permits direct phenotypic testing of individual isolates (An et al. 2022; Usyk et al. 2023). Nevertheless, short 16S rRNA amplicons provide limited taxonomic resolution, particularly among closely related *Bacillus* species, and predicted functional profiles derived from 16S data are inferential rather than direct measurements of genes or metabolic activity (Gupta et al. 2019; Douglas et al. 2020).

Previous work on jojoba-associated bacteria has focused mainly on a limited number of root endophytes and their effects during in vitro propagation (Perez-Rosales et al. 2017, 2018). We previously characterised jojoba-associated fungi and their in vitro plant growth-promoting potential (Elbakary et al. 2024). A compartment-wide assessment combining bacterial community profiling with culture-based functional screening has remained limited.

Accordingly, this study aimed to (i) describe bacterial communities in jojoba rhizosphere soil, roots, branches, leaves, and fruits using 16S rRNA amplicon sequencing; (ii) infer broad community functional potential using PICRUSt2; (iii) isolate cultivable bacteria and actinobacteria from the same compartments; and (iv) screen selected isolates for in vitro biocontrol and plant growth-promoting traits. We treated the sequencing and functional-prediction results as descriptive and hypothesis-generating and did not use them to infer causality or direct contributions to drought tolerance.

To our knowledge, this is the first study to profile bacterial communities across these jojoba compartments while also screening cultivable isolates for multiple in vitro traits. The integrated design provides a foundation for selecting candidates for higher-resolution genomic characterisation and plant-based validation.

## Materials and methods

### Collection and preparation of samples

Rhizosphere soil, roots, branches, leaves, and fruits were collected in November 2021 from five healthy, mature female jojoba shrubs at the Research Garden of the Agricultural Research Centre, Giza, Egypt (30.0201° N, 31.2067° E). The site has sandy soil and an arid climate. Three independent biological samples were collected per compartment. Rhizosphere soil firmly attached to roots at approximately 25 cm depth was collected. Samples were transported on ice and stored at 4 °C until processing. Plant tissues were washed with running tap water, rinsed with sterile distilled water for 60 s, immersed in 70% ethanol for 60 s and 2.5% sodium hypochlorite for 4 min, and rinsed three times with sterile distilled water. Surface sterilisation was verified by plating 100 µL of the final rinse on nutrient agar and starch–casein agar and confirming the absence of growth after incubation at 30 °C for 3 and 10 days, respectively (Faddetta et al. 2021).

### 16S rRNA amplicon sequencing

Total DNA was extracted from 0.5 g of each sample using the DNeasy PowerSoil DNA Isolation Kit (Qiagen, Germany) with the procedure described by Ruiz-Pérez and Zambrano (2017). DNA integrity and concentration were assessed using agarose-gel electrophoresis, a Qubit dsDNA BR Assay Kit (Thermo Fisher Scientific, USA), and a NanoDrop spectrophotometer (Thermo Fisher Scientific, USA).

Library preparation and sequencing were performed by Macrogen Inc. (Seoul, Republic of Korea). DNA concentration was re-evaluated using PicoGreen, and integrity was confirmed by agarose-gel electrophoresis. Libraries were prepared using Herculase II Fusion DNA Polymerase and the Nextera XT Index Kit v2 (Illumina, USA), checked using an Agilent 2100 Bioanalyzer, and quantified by qPCR according to the Illumina library-quantification protocol.

The V3–V4 region of the bacterial 16S rRNA gene was amplified using primers Bakt 341F (5′-CCTACGGGNGGCWGCAG-3′) and Bakt 805R (5′-GACTACHVGGGTATCTAATCC-3′). PCR consisted of 95 °C for 5 min; 25 cycles of 95 °C for 45 s, 55 °C for 30 s, and 72 °C for 45 s; and a final extension at 72 °C for 2 min. Paired-end sequencing (2 × 300 bp) was performed on an Illumina MiSeq. The run generated 532,875 read pairs (1,065,750 individual reads), corresponding to a mean of 106,575 read pairs per compartment-level library.

### Taxonomic and diversity analysis

Raw FASTQ files were deposited in the DDBJ Sequence Read Archive. Reads passing the Illumina instrument filter were analysed using the Illumina BaseSpace 16S Metagenomics application (v1.1.2). The application excludes reads shorter than 100 bp and uses the Ribosomal Database Project naïve Bayesian classifier with the Greengenes reference database to generate hierarchical taxonomic assignments, read counts, relative abundances, and Shannon diversity indices. Sequence quality was independently inspected with FastQC v0.12.0. Because quality-trimming parameters are not user-configurable in the BaseSpace application, no additional user-defined Phred-score filtering was applied. A five-set Venn diagram of detected genera was generated using the Ghent University web tool (Gajardo et al. 2016). Community profiles were analysed descriptively at the compartment-library level; no inferential comparison among plant compartments was performed.

### Functional prediction using PICRUSt2

Functional prediction was conducted separately from the BaseSpace taxonomic analysis. Raw paired-end reads were imported into QIIME 2 (qiime2-amplicon-2025.7) and processed with DADA2 using trim-left-f = 17, trim-left-r = 21, trunc-len-f = 280, and trunc-len-r = 220. DADA2 performed quality filtering, error correction, paired-read merging, chimera removal, and amplicon sequence variant (ASV) inference. Representative ASVs and the feature table were analysed with the PICRUSt2 full pipeline on Galaxy. ASVs were placed in the PICRUSt2 reference tree using EPA-ng; KEGG orthologues and pathway abundances were then inferred (Douglas et al. 2020). PICRUSt2 estimates functional potential from phylogenetic placement and reference genomes; it does not measure gene presence directly in the sampled communities, gene expression, metabolite production, or pathway activity. The predictions were therefore interpreted only as hypothesis-generating community-level estimates and were not assigned to individual cultured isolates.

### Isolation of endophytic and rhizosphere-associated microorganisms

For rhizosphere isolation, 10 g of soil was suspended in 90 mL sterile water and shaken for 1 h. Serial dilutions (10−5 to 10−7) were spread (100 µL) on nutrient agar and tryptic soy agar for bacterial isolation and on starch–casein agar for actinobacterial isolation. Plates were incubated at 30 °C for 3 days (bacteria) or 10 days (actinobacteria) (Vinayarani and Prakash 2018; Sapkota et al. 2020).

For endophyte isolation, surface-sterilised tissues were cut into approximately 6-mm pieces and placed on nutrient agar, tryptic soy agar, and starch–casein agar. Plates were incubated at 30 °C for 3 days for bacteria and 10 days for actinobacteria. Morphologically distinct colonies were repeatedly subcultured to obtain pure isolates.

### Chitinase activity

Chitinase activity was screened on colloidal-chitin agar as described by Hsu and Lockwood (1975). The medium contained, per litre, 2 g KH2PO4, 0.3 g MgSO4·7H2O, 1.4 g (NH4)2SO4, 0.5 g CaCl2·2H2O, 0.5 g peptone, 0.3 g urea, 1 mL trace-element solution, 20 g agar, and 5 g colloidal chitin; the pH was adjusted to 6.0. A 100-µL culture suspension was inoculated into a central well. Plates were incubated at 30 °C for 3 days for bacteria and 10 days for actinobacteria, flooded with iodine for 5 min, and examined for a clearance zone. The enzyme index (EI) was calculated as the diameter of the hydrolysis zone divided by the colony diameter.

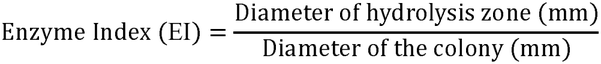

### Antagonistic activity assay

Antagonistic activity against *Alternaria alternata* (SCUF0000310), *Fusarium oxysporum* (SCUF000091), and *Rhizoctonia solani* (SCUF0000317) was assessed using a dual-culture assay on potato dextrose agar (Anith et al. 2021).

A fungal plug was placed in the centre of each test plate, and bacterial isolates were inoculated at equal distances on either side (Fig. 1). Control plates contained the fungal plug without a bacterial isolate. Plates were incubated at 30 °C for 7 days. Percentage inhibition was calculated as I (%) = [(CR − R)/CR] × 100, where CR is the mean fungal-colony radius in the control and R is the radius measured toward the bacterial isolate in the test plate (Ji et al. 2013).

**Fig. 1.**
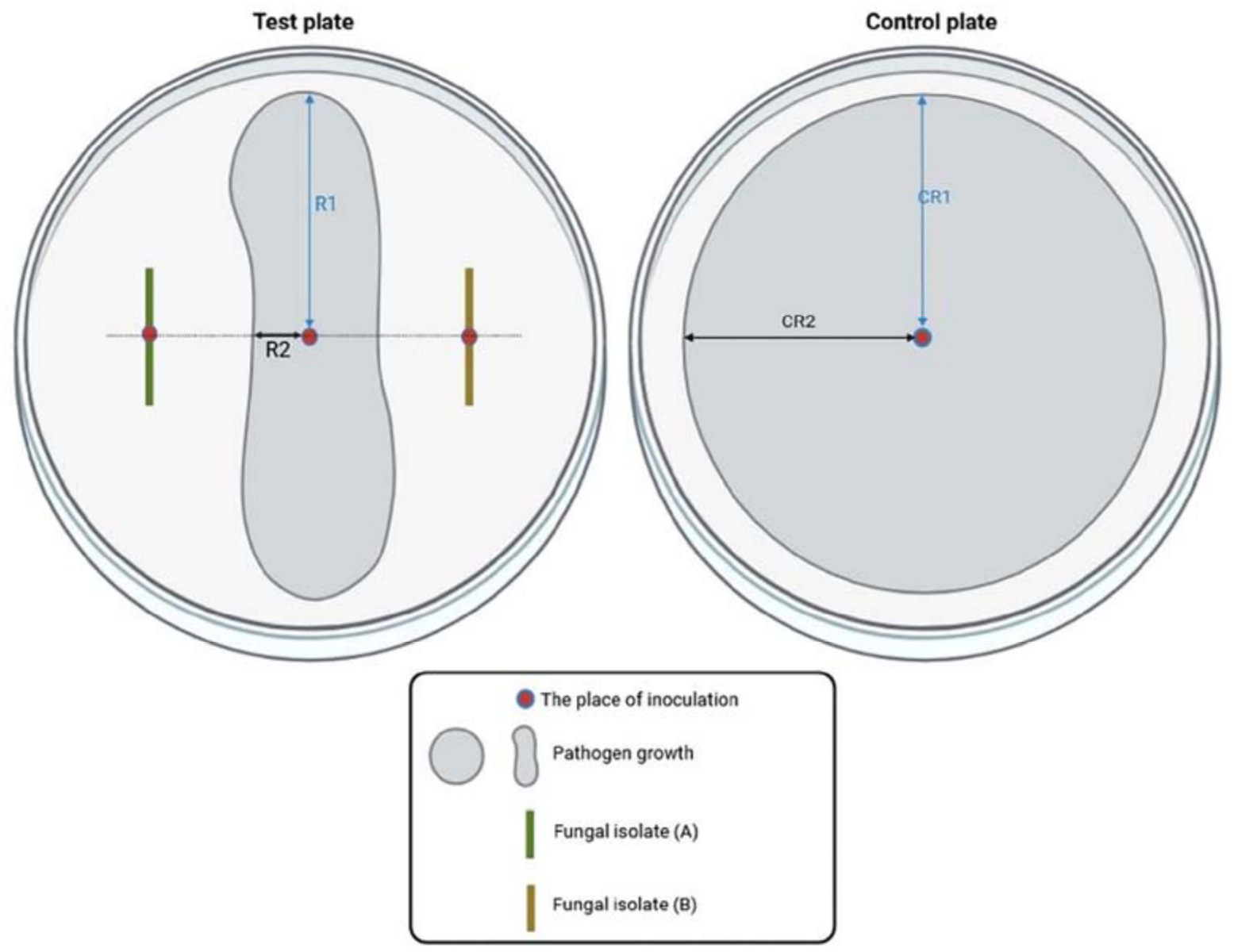
Schematic of the dual-culture antagonism assay. In test plates, the fungal pathogen was placed centrally and bacterial isolates were inoculated at equal distances on either side. Control plates contained the fungal pathogen only. CR, colony radius in the control plate; R, colony radius measured toward the bacterial isolate in the test plate.

In this equation, I is the percentage inhibition, CR is the mean colony radius in the control plate, and R is the corresponding radius in the test plate.

### Molecular identification and phylogenetic analysis

Genomic DNA was extracted from seven selected isolates using the GeneJET Genomic DNA Purification Kit (Thermo Fisher Scientific, USA). A partial 16S rRNA gene fragment was amplified with primers 27F (5′-AGAGTTTGATCMTGGCTCAG-3′) and 1492R (5′-TACGGYTACCTTGTTACGACTT-3′). PCR consisted of 94 °C for 5 min; 30 cycles of 94 °C for 30 s, 58 °C for 30 s, and 72 °C for 90 s; and a final extension at 72 °C for 10 min. Amplicons were verified by agarose-gel electrophoresis, purified using the PureLink PCR Purification Kit, and Sanger sequenced by Macrogen Inc. Taxonomic similarity was evaluated by BLASTN against bacterial 16S rRNA RefSeq records in NCBI. Study sequences and 24 closely related reference sequences were aligned using ClustalW in MEGA11. A maximum-likelihood tree was reconstructed using the Kimura two-parameter substitution model, and branch support was evaluated with 1,000 bootstrap replicates. Species names based on 16S rRNA similarity are reported as provisional closest matches. Because partial 16S rRNA sequences do not reliably distinguish several closely related *Bacillus* taxa, the isolates should not be considered definitively identified at species level without multilocus sequence analysis, whole-genome sequencing, or genome-based metrics.

### In vitro plant growth-promoting assays

Following primary screening of all 52 cultivable isolates, seven isolates were selected for molecular identification and plant growth-promoting assays on the basis of their overall antagonistic performance. Broad-spectrum activity against one or more test fungi was prioritised, and chitinase production was used as an additional rather than mandatory criterion. Thus, isolates with strong antagonistic activity were retained even when no chitinase activity was detected.

### Siderophore production

Siderophore production was quantified using the chrome azurol S (CAS) microplate assay (Schwyn and Neilands 1987; Arora and Verma 2017). CAS reagent was prepared by combining 121 mg CAS in 100 mL distilled water with 20 mL of 1 mM FeCl3·6H2O in 10 mM HCl and 20 mL HDTMA solution. Culture supernatant (100 µL) was mixed with 100 µL CAS reagent in a 96-well plate, incubated, and measured at 630 nm with a Spectra Max M5e microplate reader. Four replicate wells were analysed per strain.

Siderophore units were calculated as SU (%) = [(Ar − As)/Ar] × 100 (Maheshwari et al. 2019), where Ar is the absorbance of CAS reagent mixed with uninoculated medium and As is the absorbance of CAS reagent mixed with culture filtrate.

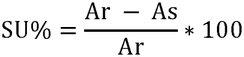

In this equation, SU is the percentage of siderophore units, Ar is the reference absorbance, and As is the sample absorbance.

### Indole-3-acetic acid (IAA) production

IAA production was measured using Salkowski reagent (Gordon and Weber 1951). Each isolate was grown in tryptic soy broth at 30 °C and 150 rpm for 24 h. One millilitre of culture (1 × 10^6 CFU mL−1) was inoculated into 50 mL tryptic soy broth with or without 0.5 g L−1 L-tryptophan and incubated in darkness at 30 °C and 150 rpm for 72 h.

Cultures were centrifuged at 4,000 rpm for 10 min. One millilitre of supernatant was mixed with 2 mL Salkowski reagent and incubated at room temperature for 30 min. Triplicates of each strain were independently performed, and the absorbance was measured at 530 nm, and IAA concentration was calculated from a standard curve prepared with analytical-grade IAA (Paiter et al. 2019).

### Phosphate solubilisation

Phosphate solubilisation was quantified using the molybdate-blue method (Watanabe and Olsen 1965). A 0.1-mL aliquot of bacterial culture (1 × 10^8 CFU mL−1) was inoculated into Pikovskaya broth containing tricalcium phosphate and incubated at 28 °C and 180 rpm for 7 days. Cultures were centrifuged at 3,000 × g for 10 min, and the supernatants were collected.

Soluble phosphorus was measured as described by Jha et al. (2009). One millilitre of filtrate was mixed with 10 mL chloromolybdic acid reagent, diluted to 40 mL, treated with 1 mL chlorostannous acid reagent, and brought to 50 mL. Absorbance was recorded at 600 nm against an uninoculated-medium blank. Concentrations were calculated from a phosphorus standard curve, and the final culture pH was recorded.

Absorbance was measured with a Thermo Nicolet Evolution 100 spectrophotometer (Thermo Fisher Scientific, USA), and three independent replicates per strain were performed.

### Statistical analysis

Two-way ANOVA was used to analyse various assays, and Tukey’s multiple comparisons test was then used. The statistical analysis was conducted using GraphPad Prism software version 8.0. The mean ± standard deviation was used to express all the results. The p-value of less than 0.05 (p<0.05) was considered statistically significant.

## Results

### Bacterial community profiles

The five compartment-level libraries were deposited under accession numbers DRR416895 (soil), DRR420932 (root), DRR420931 (branch), DRR420930 (leaf), and DRR416896 (fruit). Across the libraries, 1,065,750 individual reads were generated. The proportion classified to genus level ranged from 68.91% in branch to 85.27% in soil. Shannon diversity was substantially higher in rhizosphere soil (3.172) than in the tissue libraries (0.717–0.882), and soil also contained the greatest number of detected genera (665 compared with 91–252 in plant tissues). These descriptive results indicate a richer and more even bacterial profile in the rhizosphere than in the analysed tissue libraries.

Twenty-nine phyla and 696 genera were detected across all compartments. Proteobacteria dominated the rhizosphere-soil library, whereas Cyanobacteria assignments predominated in the four tissue libraries (Fig. 2). At genus level, *Sphingobium* was most abundant in soil, while *Calothrix* dominated the tissue libraries (Fig. 3). Forty-two genera were detected in all five compartments, and soil and root shared 121 genera (Fig. 4). *Symploca* was detected in all four tissue libraries but not in soil. Because chloroplast 16S rRNA sequences can be assigned within Cyanobacteria, the high tissue-associated Cyanobacteria signal requires validation before it is interpreted as a bacterial endophytic community.

**Fig. 2.**
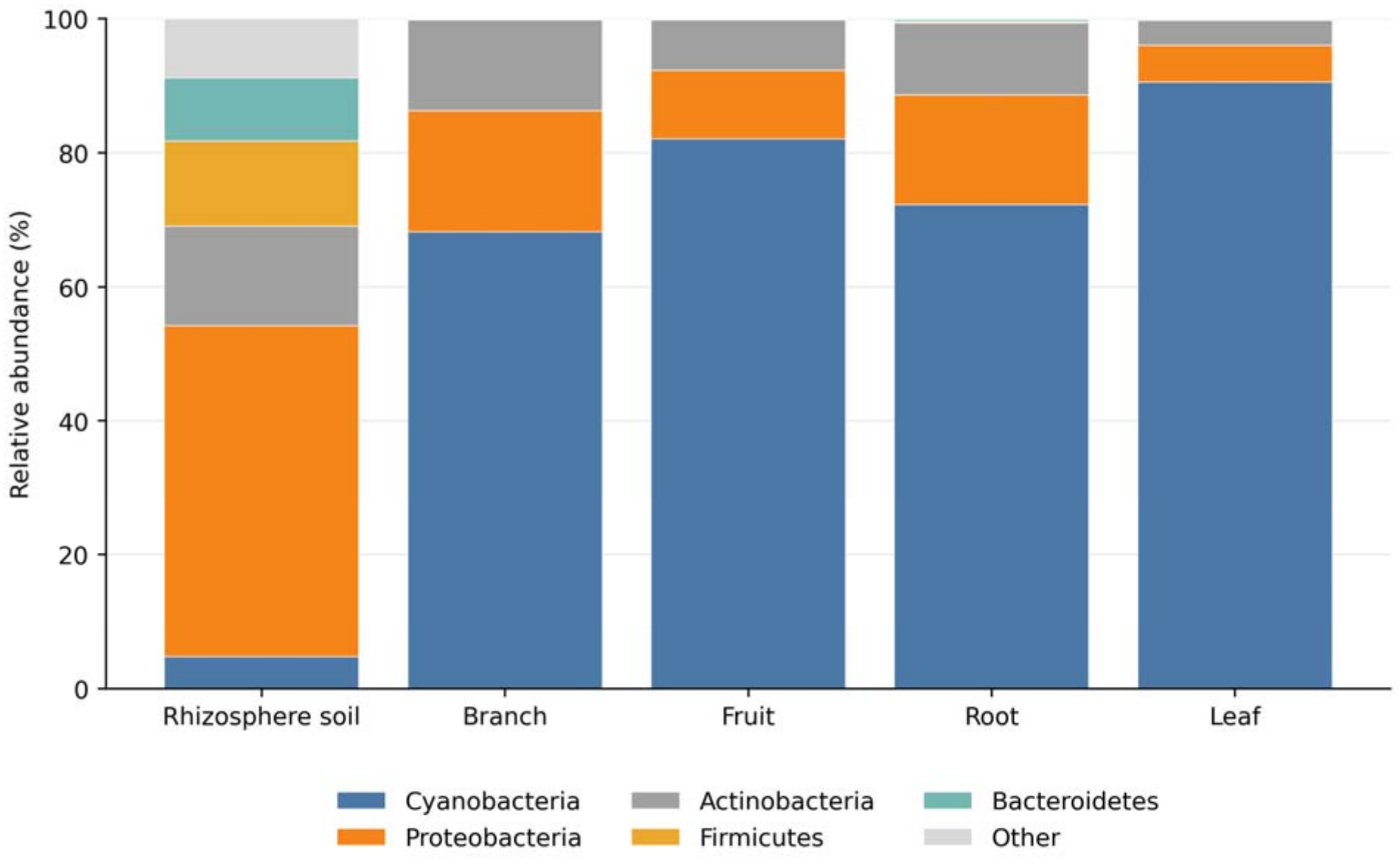
Relative abundance of dominant bacterial phyla in rhizosphere soil and jojoba tissues. The five most abundant phyla across the dataset are shown separately; all remaining assignments are combined as “Other”. Values are descriptive proportions of classified reads. For each compartment, three biological replicates were pooled for independent sequencing library.

**Fig. 3.**
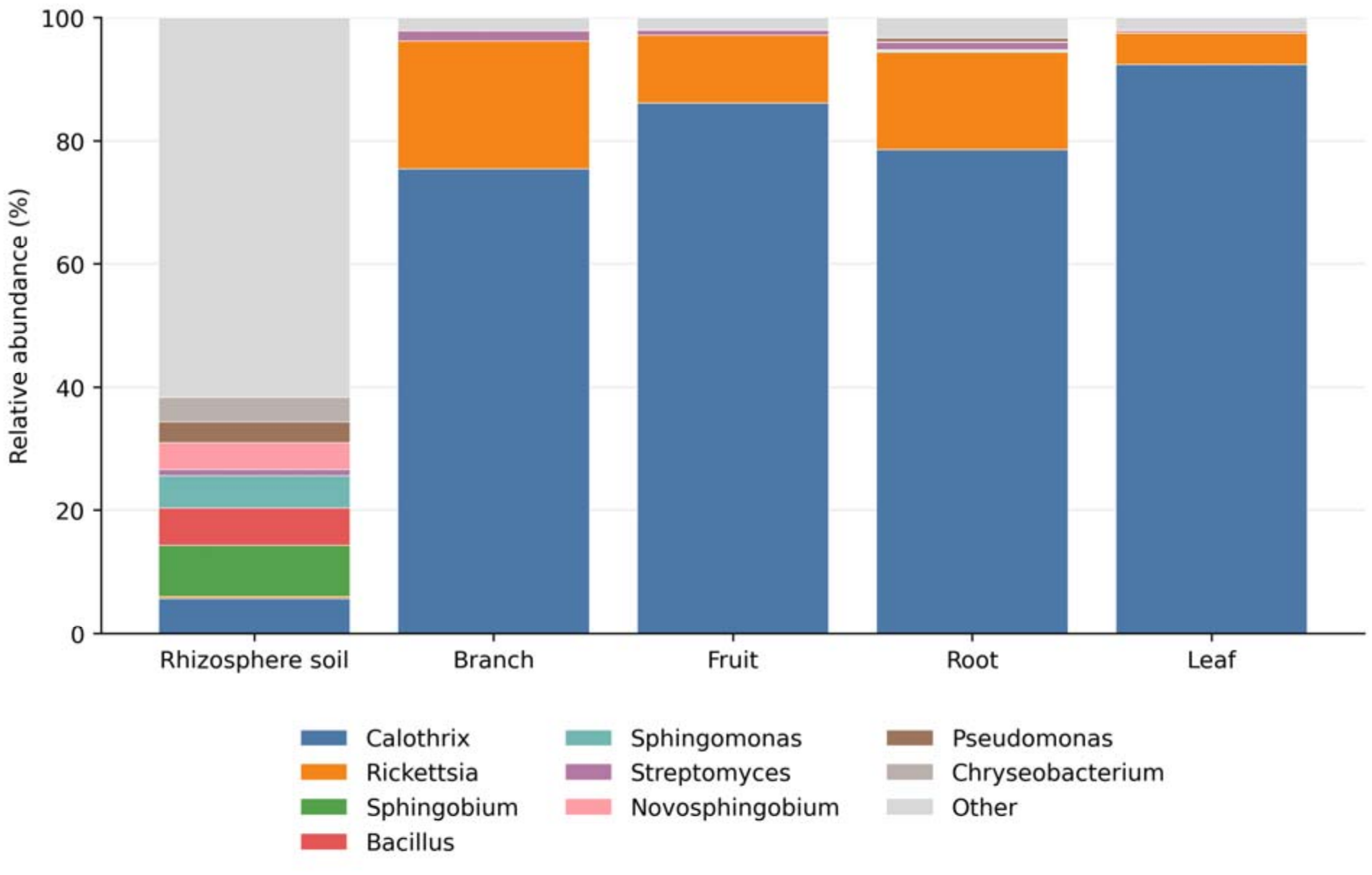
Relative abundance of the nine most abundant bacterial genera across rhizosphere soil and jojoba tissues; all remaining genera are combined as “Other”. Values are descriptive proportions of classified reads. For each compartment, three biological replicates were pooled for independent sequencing library.

**Fig. 4.**
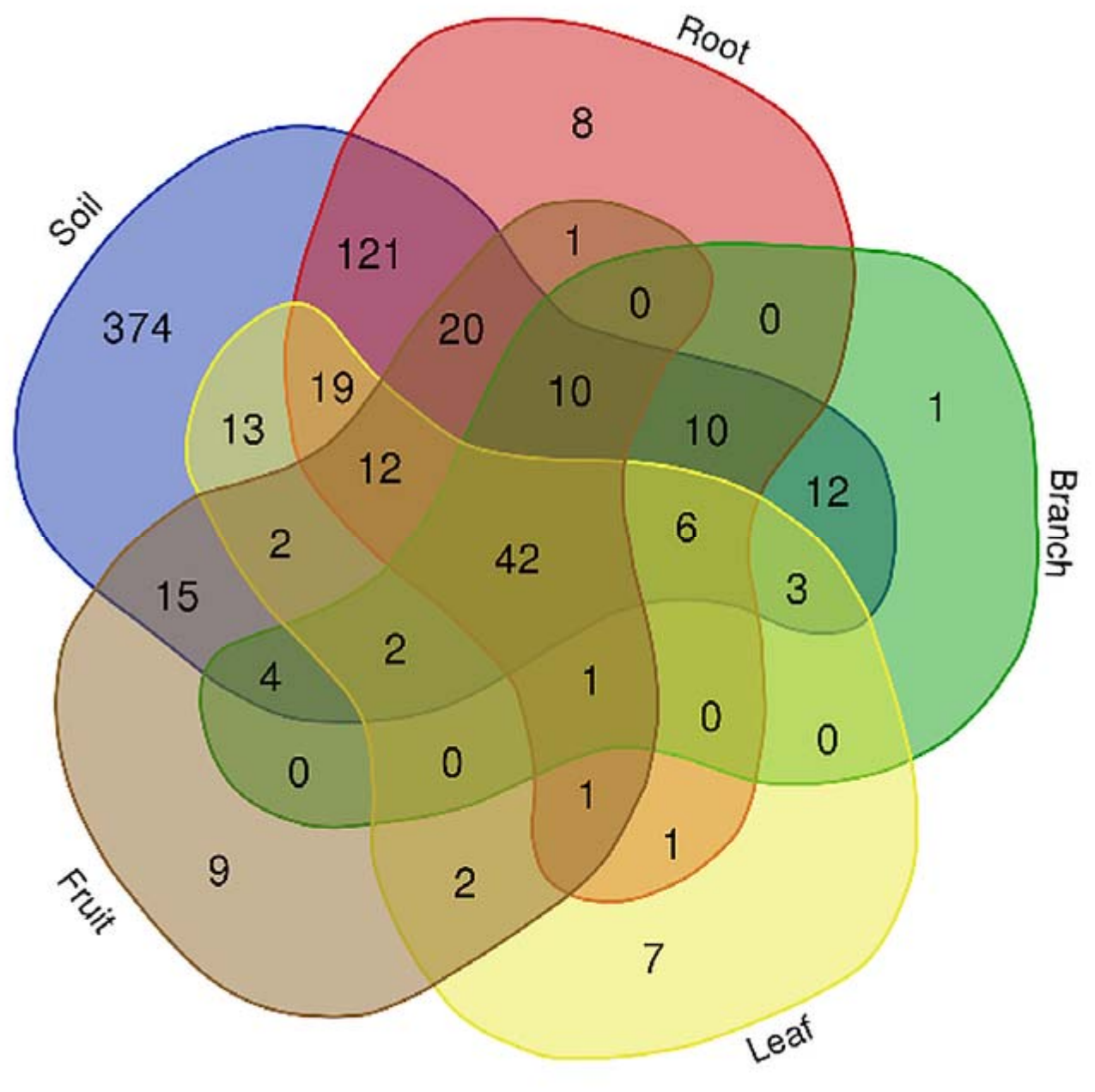
Venn diagram showing unique and shared bacterial genera detected in rhizosphere soil, root, branch, leaf, and fruit libraries. Numbers indicate the counts of genera within each unique or overlapping set.

### PICRUSt2-predicted functional profiles

PICRUSt2 inferred 6,945 KEGG orthologues and 401 pathways. At KEGG level 2, amino-acid metabolism, carbohydrate metabolism, and metabolism of cofactors and vitamins were among the most abundant predicted categories (Fig. 5). Eighty level-3 pathways were represented across the libraries, including purine metabolism, ubiquinone and other terpenoid-quinone biosynthesis, degradation of aromatic compounds, and porphyrin and chlorophyll metabolism. These results describe predicted community functional potential; they do not demonstrate the presence, expression, or activity of specific genes or pathways.

**Fig. 5.**
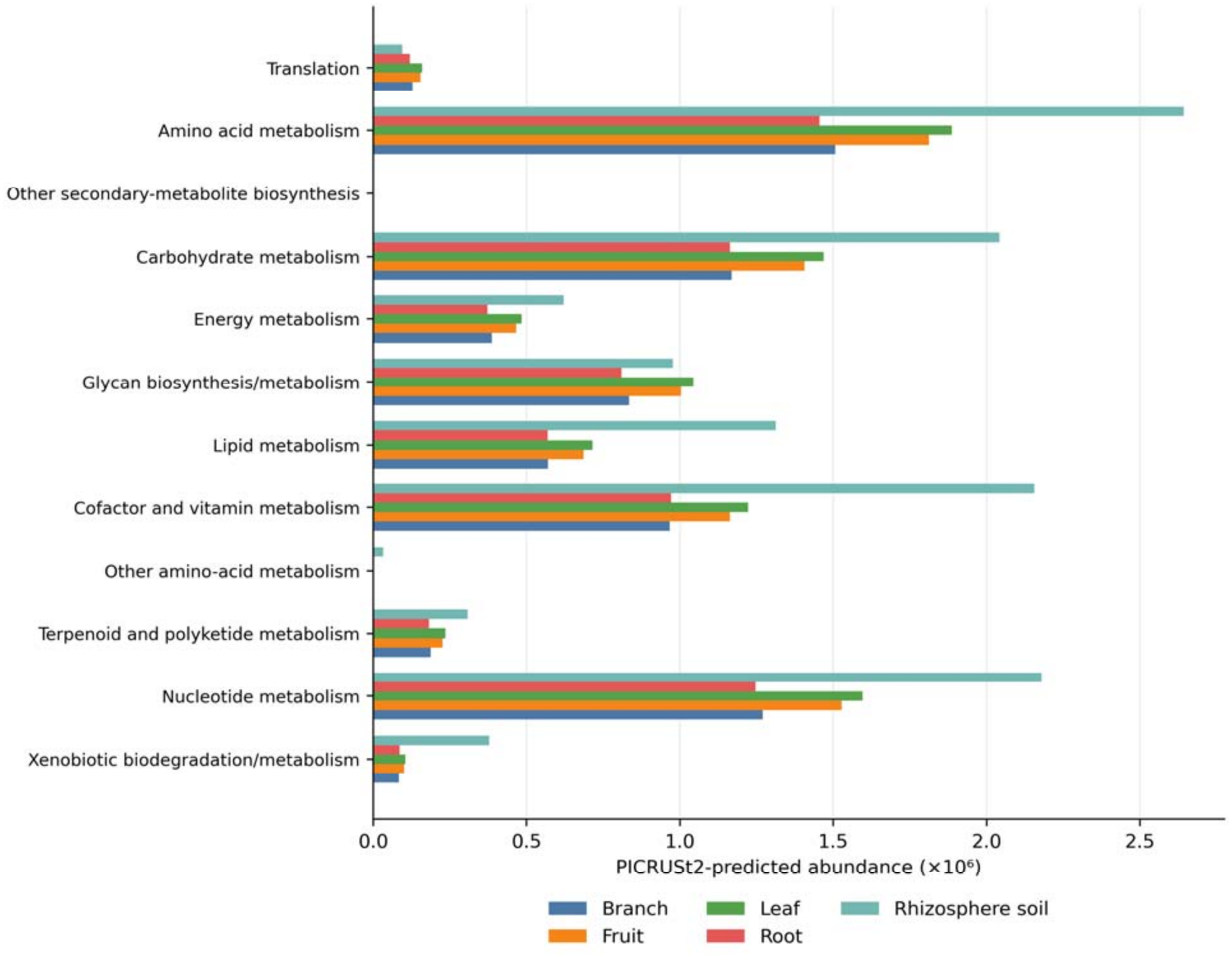
PICRUSt2-predicted KEGG level-2 functional profiles across rhizosphere soil and jojoba tissues. Values are inferred abundances derived from 16S rRNA ASVs and reference genomes, not direct measurements of gene content, expression, or metabolic activity. For each compartment, three biological replicates were pooled for independent sequencing library.

### Recovery of cultivable microorganisms

Fifty-two bacterial and actinobacterial isolates were purified: 12 from rhizosphere soil, 15 from roots, 6 from branches, 7 from leaves, and 12 from fruits. This culture collection was subsequently screened for chitinase and antagonistic activity.

### In vitro biocontrol traits

#### Chitinase activity

Nineteen of the 52 isolates produced detectable chitinase activity, with enzyme indices from 1.1 to 9.0 (Table 1). EJ-JLA2 had the highest enzyme index (9.0), followed by EJ-JLA1 (8.0); most isolates showed no detectable clearance. Thus, strong chitinase activity was restricted to a small subset of the cultivable collection.

**Table 1.** Chitinase activity of the 52 cultivable bacterial and actinobacterial isolates. Values are mean ± SD. Different lowercase letters indicate significant differences among isolates by one-way ANOVA followed by Tukey’s test (p < 0.05). Each isolate was evaluated in triplicates.

| **Isolate Code** | **Enzymatic Index (EI)** |
|---|---|
| EJ-JBA1 | 2.9 ± 0.1<sup>g</sup> |
| EJ-JBA2 | 4.0 ± 0.1<sup>f</sup> |
| EJ-JBB1 | 0 ± 0<sup>z</sup> |
| EJ-JBB2 | 0 ± 0<sup>z</sup> |
| EJ-JBB3 | 0 ± 0<sup>z</sup> |
| EJ-JBB4 | 0 ± 0<sup>z</sup> |
| EJ-JFB1 | 2.8 ± 0.1<sup>g</sup> |
| EJ-JFB10 | 0 ± 0<sup>z</sup> |
| EJ-JFB11 | 0 ± 0<sup>z</sup> |
| EJ-JFB12 | 0 ± 0<sup>z</sup> |
| EJ-JFB2 | 0 ± 0<sup>z</sup> |
| EJ-JFB3 | 0 ± 0<sup>z</sup> |
| EJ-JFB4 | 0 ± 0<sup>z</sup> |
| EJ-JFB5 | 0 ± 0<sup>z</sup> |
| EJ-JFB6 | 0 ± 0<sup>z</sup> |
| EJ-JFB7 | 0 ± 0<sup>z</sup> |
| EJ-JFB8 | 0 ± 0<sup>z</sup> |
| EJ-JFB9 | 1.8<sup>jk</sup>±0.1 |
| EJ-JLA1 | 8.0 ± 0.2<sup>b</sup> |
| EJ-JLA2 | 9.0 ± 0.1<sup>a</sup> |
| EJ-JLB1 | 1.3<sup>lm</sup>±0.1 |
| EJ-JLB2 | 0 ± 0<sup>z</sup> |
| EJ-JLB3 | 1.1 ± 0.1<sup>m</sup> |
| EJ-JLB4 | 1.4<sup>lm</sup>±0.1 |
| EJ-JLB5 | 0 ± 0<sup>z</sup> |
| EJ-JRA1 | 2.3 ± 0.1<sup>i</sup> |
| EJ-JRA2 | 0 ± 0<sup>z</sup> |
| EJ-JRA3 | 0 ± 0<sup>z</sup> |
| EJ-JRA4 | 0 ± 0<sup>z</sup> |
| EJ-JRA5 | 6.4 ± 0.1<sup>c</sup> |
| EJ-JRA6 | 6.0 ± 0.2<sup>d</sup> |
| EJ-JRA7 | 3.4 ± 0.1<sup>e</sup> |
| EJ-JRA8 | 2.6 ± 0.1<sup>h</sup> |
| EJ-JRB1 | 1.1 ± 0.1<sup>m</sup> |
| EJ-JRB2 | 0 ± 0<sup>z</sup> |
| EJ-JRB3 | 0 ± 0<sup>z</sup> |
| EJ-JRB4 | 0 ± 0<sup>z</sup> |
| EJ-JRB5 | 0 ± 0<sup>z</sup> |
| EJ-JRB6 | 0 ± 0<sup>z</sup> |
| EJ-JRB7 | 0 ± 0<sup>z</sup> |
| EJ-JSA1 | 1.6<sup>kl</sup>±0.1 |
| EJ-JSA2 | 1.1 ± 0.1<sup>m</sup> |
| EJ-JSA3 | 1.9 ± 0.1<sup>j</sup> |
| EJ-JSA4 | 3.4 ± 0.1<sup>e</sup> |
| EJ-JSA5 | 0 ± 0<sup>z</sup> |
| EJ-JSB1 | 0 ± 0<sup>z</sup> |
| EJ-JSB2 | 0 ± 0<sup>z</sup> |
| EJ-JSB3 | 0 ± 0<sup>z</sup> |
| EJ-JSB4 | 0 ± 0<sup>z</sup> |
| EJ-JSB5 | 0 ± 0<sup>z</sup> |
| EJ-JSB6 | 0 ± 0<sup>z</sup> |
| EJ-JSB7 | 0 ± 0<sup>z</sup> |

#### Antagonistic activity

Antagonistic activity differed by pathogen (Table 2; Fig. 6). Twenty-seven isolates inhibited *F. oxysporum* (2.0– 26.0%), with EJ-JFB12 showing the greatest inhibition (26.0%). Sixteen isolates inhibited *A. alternata* (3.3–50.0%), and EJ-JRA4 had the greatest activity (50.0%). Fourteen isolates inhibited *R. solani* (5.6–58.9%); EJ-JBA2 and EJ-JRA4 both reached 58.9%. EJ-JBA2 combined activity against all three fungi, whereas EJ-JRA4 was particularly active against *A. alternata* and *R. solani* despite lacking detectable chitinase. This pattern supported selection of isolates with complementary rather than identical in vitro biocontrol traits.

**Fig. 6.**
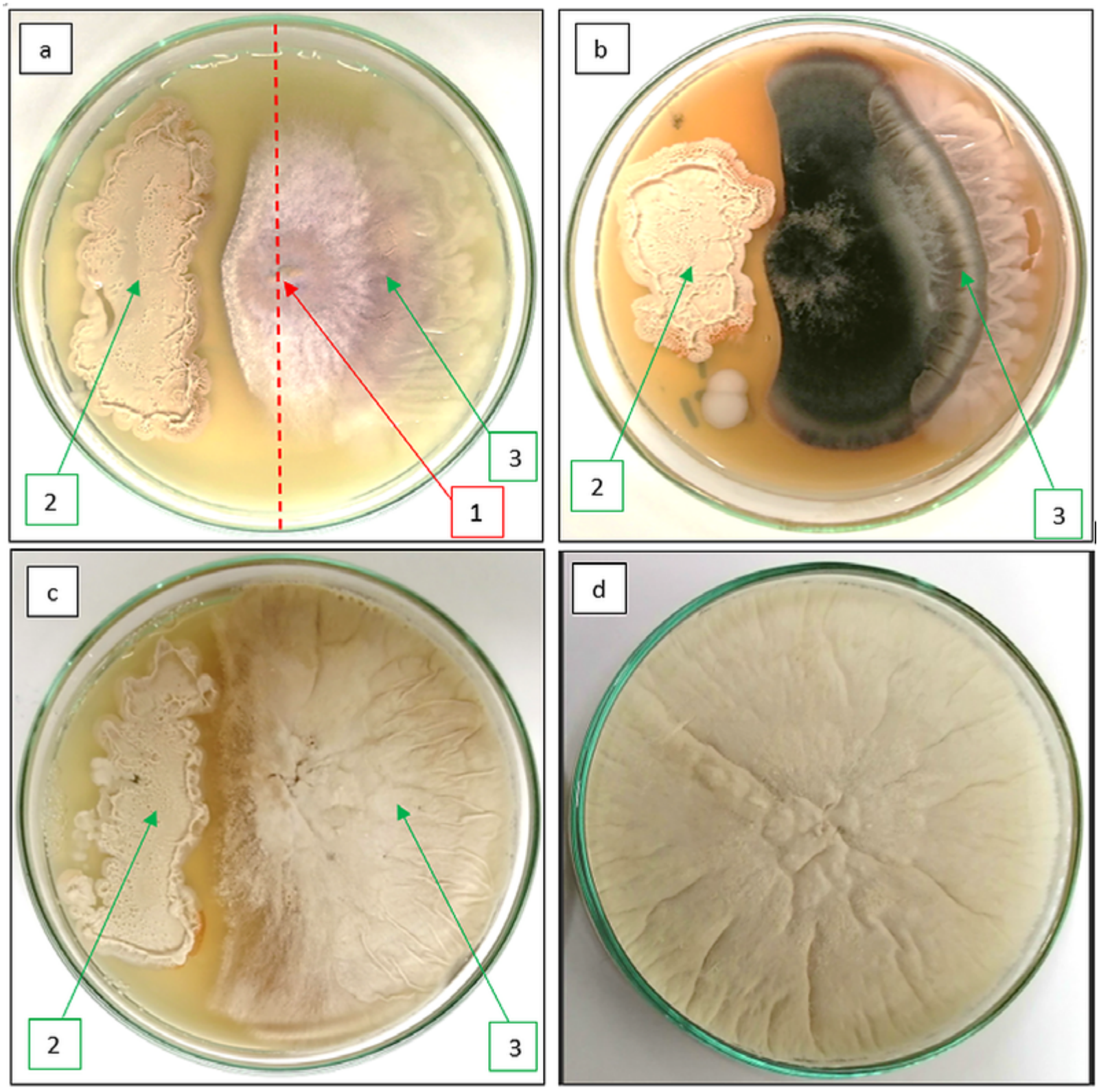
Representative dual-culture plates. (a) *F. oxysporum* was inoculated centrally (1), with *B. velezensis* EJ-JBB1 (2) and a second test isolate (3) placed on opposite sides. (b) Test plate containing *A. alternata*. (c) Test plate containing *R. solani*. (d) *R. solani* control plate without a bacterial isolate. Arrows indicate inoculation positions; images are representative of the replicate assays.

**Table 2.** Inhibition (%) of three phytopathogenic fungi by the 52 cultivable isolates. Values are mean ± SD. Within each pathogen column, different lowercase letters indicate significant differences among isolates by one-way ANOVA followed by Tukey’s test (p < 0.05). Each isolate was performed in triplicates plates against each pathogen.

| **Isolate Code** | ***Fusarium oxysporum*** | ***Alternaria alternata*** | ***Rhizoctonia solani*** |
|---|---|---|---|
| EJ-JBA1 | 16 ± 0.1<sup>f</sup> | 25.0 ± 0.1<sup>a</sup> | 57.8 ± 0.2<sup>a</sup> |
| EJ-JBA2 | 22 ± 0.2<sup>b</sup> | 25.0 ± 0.2<sup>a</sup> | 58.9 ± 0.1<sup>b</sup> |
| EJ-JBB1 | 14 ± 0.1<sup>d</sup> | 10.0 ± 0.1<sup>b</sup> | 35.6 ± 0.1<sup>c</sup> |
| EJ-JBB2 | 0 ± 0<sup>k</sup> | 0.0 ± 0<sup>c</sup> | 0.0 ± 0<sup>g</sup> |
| EJ-JBB3 | 0 ± 0<sup>k</sup> | 38.3 ± 0.2<sup>g</sup> | 30.0 ± 0.3<sup>d</sup> |
| EJ-JBB4 | 0 ± 0<sup>k</sup> | 11.7 ± 0.3<sup>f</sup> | 5.6 ± 0.3<sup>f</sup> |
| EJ-JFB1 | 20 ± 0.3<sup>c</sup> | 0.0 ± 0<sup>c</sup> | 8.9 ± 0.2<sup>h</sup> |
| EJ-JFB10 | 10 ± 0.1<sup>g</sup> | 0.0 ± 0<sup>c</sup> | 0.0 ± 0<sup>g</sup> |
| EJ-JFB11 | 16 ± 0.2<sup>f</sup> | 0.0 ± 0<sup>c</sup> | 0.0 ± 0<sup>g</sup> |
| EJ-JFB12 | 26 ± 0.1<sup>a</sup> | 3.3 ± 0.1<sup>d</sup> | 10.0 ± 0.1<sup>i</sup> |
| EJ-JFB2 | 0 ± 0<sup>k</sup> | 0.0 ± 0<sup>c</sup> | 0.0 ± 0<sup>g</sup> |
| EJ-JFB3 | 16 ± 0.1<sup>f</sup> | 0.0 ± 0<sup>c</sup> | 27.8 ± 0.2<sup>e</sup> |
| EJ-JFB4 | 0 ± 0<sup>k</sup> | 0.0 ± 0<sup>c</sup> | 0.0 ± 0<sup>g</sup> |
| EJ-JFB5 | 0 ± 0<sup>k</sup> | 0.0 ± 0<sup>c</sup> | 0.0 ± 0<sup>g</sup> |
| EJ-JFB6 | 16 ± 0.2<sup>f</sup> | 0.0 ± 0<sup>c</sup> | 0.0 ± 0<sup>g</sup> |
| EJ-JFB7 | 16 ± 0.1<sup>f</sup> | 0.0 ± 0<sup>c</sup> | 0.0 ± 0<sup>g</sup> |
| EJ-JFB8 | 6 ± 0.4<sup>h</sup> | 0.0 ± 0<sup>c</sup> | 0.0 ± 0<sup>g</sup> |
| EJ-JFB9 | 14 ± 0.1<sup>e</sup> | 0.0 ± 0<sup>c</sup> | 0.0 ± 0<sup>g</sup> |
| EJ-JLA1 | 0 ± 0<sup>k</sup> | 0.0 ± 0<sup>c</sup> | 0.0 ± 0<sup>g</sup> |
| EJ-JLA2 | 0 ± 0<sup>k</sup> | 3.3 ± 0.2<sup>d</sup> | 0.0 ± 0<sup>g</sup> |
| EJ-JLB1 | 10 ± 0.5<sup>g</sup> | 0.0 ± 0<sup>c</sup> | 0.0 ± 0<sup>g</sup> |
| EJ-JLB2 | 16 ± 0.1<sup>f</sup> | 0.0 ± 0<sup>c</sup> | 0.0 ± 0<sup>g</sup> |
| EJ-JLB3 | 10 ± 0.3<sup>g</sup> | 0.0 ± 0<sup>c</sup> | 0.0 ± 0<sup>g</sup> |
| EJ-JLB4 | 16 ± 0.2<sup>f</sup> | 0.0 ± 0<sup>c</sup> | 0.0 ± 0<sup>g</sup> |
| EJ-JLB5 | 16 ± 0.1<sup>f</sup> | 0.0 ± 0<sup>c</sup> | 5.6 ± 0.1<sup>f</sup> |
| EJ-JRA1 | 0 ± 0<sup>k</sup> | 0.0 ± 0<sup>c</sup> | 0.0 ± 0<sup>g</sup> |
| EJ-JRA2 | 0 ± 0<sup>k</sup> | 5.0 ± 0.2<sup>e</sup> | 0.0 ± 0<sup>g</sup> |
| EJ-JRA3 | 0 ± 0<sup>k</sup> | 0.0 ± 0<sup>c</sup> | 53.3 ± 0.2<sup>k</sup> |
| EJ-JRA4 | 4 ± 0.3<sup>j</sup> | 50.0 ± 0.3<sup>h</sup> | 58.9 ± 0.1<sup>b</sup> |
| EJ-JRA5 | 0 ± 0<sup>k</sup> | 3.3 ± 0.1<sup>d</sup> | 0.0 ± 0<sup>g</sup> |
| EJ-JRA6 | 0 ± 0<sup>k</sup> | 0.0 ± 0<sup>c</sup> | 0.0 ± 0<sup>g</sup> |
| EJ-JRA7 | 0 ± 0<sup>k</sup> | 0.0 ± 0<sup>c</sup> | 0.0 ± 0<sup>g</sup> |
| EJ-JRA8 | 0 ± 0<sup>k</sup> | 0.0 ± 0<sup>c</sup> | 0.0 ± 0<sup>g</sup> |
| EJ-JRB1 | 18 ± 0.1<sup>j</sup> | 0.0 ± 0<sup>c</sup> | 5.6 ± 0.2<sup>f</sup> |
| EJ-JRB2 | 8 ± 0.2<sup>i</sup> | 0.0 ± 0<sup>c</sup> | 0.0 ± 0<sup>g</sup> |
| EJ-JRB3 | 14 ± 0.4<sup>d</sup> | 0.0 ± 0<sup>c</sup> | 0.0 ± 0<sup>g</sup> |
| EJ-JRB4 | 2 ± 0.1<sup>i</sup> | 0.0 ± 0<sup>c</sup> | 0.0 ± 0<sup>g</sup> |
| EJ-JRB5 | 16 ± 0.3<sup>f</sup> | 5.0 ± 0.2<sup>e</sup> | 0.0 ± 0<sup>g</sup> |
| EJ-JRB6 | 10 ± 0.2<sup>g</sup> | 0.0 ± 0<sup>c</sup> | 0.0 ± 0<sup>g</sup> |
| EJ-JRB7 | 10 ± 0.1<sup>g</sup> | 0.0 ± 0<sup>c</sup> | 0.0 ± 0<sup>g</sup> |
| EJ-JSA1 | 2 ± 0.1<sup>k</sup> | 23.3 ± 0.3<sup>i</sup> | 0.0 ± 0<sup>g</sup> |
| EJ-JSA2 | 0 ± 0<sup>k</sup> | 20.0 ± 0.2<sup>j</sup> | 0.0 ± 0<sup>g</sup> |
| EJ-JSA3 | 0 ± 0<sup>k</sup> | 5.0 ± 0.1<sup>e</sup> | 0.0 ± 0<sup>g</sup> |
| EJ-JSA4 | 0 ± 0<sup>k</sup> | 11.7 ± 0.2<sup>f</sup> | 0.0 ± 0<sup>g</sup> |
| EJ-JSA5 | 20 ± 0.2<sup>c</sup> | 11.7 ± 0.1<sup>f</sup> | 0.0 ± 0<sup>g</sup> |
| EJ-JSB1 | 0 ± 0<sup>k</sup> | 0.0 ± 0<sup>c</sup> | 0.0 ± 0<sup>g</sup> |
| EJ-JSB2 | 0 ± 0<sup>k</sup> | 0.0 ± 0<sup>c</sup> | 0.0 ± 0<sup>g</sup> |
| EJ-JSB3 | 0 ± 0<sup>k</sup> | 0.0 ± 0<sup>c</sup> | 0.0 ± 0<sup>g</sup> |
| EJ-JSB4 | 0 ± 0<sup>k</sup> | 0.0 ± 0<sup>c</sup> | 25.6 ± 0.1<sup>j</sup> |
| EJ-JSB5 | 0 ± 0<sup>k</sup> | 0.0 ± 0<sup>c</sup> | 0.0 ± 0<sup>g</sup> |
| EJ-JSB6 | 0 ± 0<sup>k</sup> | 0.0 ± 0<sup>c</sup> | 0.0 ± 0<sup>g</sup> |
| EJ-JSB7 | 0 ± 0<sup>k</sup> | 0.0 ± 0<sup>c</sup> | 5.6 ± 0.2<sup>f</sup> |

#### Provisional identification and phylogenetic placement of selected isolates

BLASTN and maximum-likelihood analysis placed the seven selected isolates within four genera: *Bacillus*, *Enterobacter*, *Psychrobacter*, and *Streptomyces* (Table 3; Fig. 7). The closest 16S rRNA matches ranged from 99.49% to 99.90% identity. Four isolates clustered with named *Bacillus* reference sequences, while the remaining isolates grouped with *Enterobacter*, *Psychrobacter*, or *Streptomyces* references. These assignments are reported as provisional closest matches because the partial 16S rRNA sequences, particularly within *Bacillus*, are insufficient for definitive species-level identification.

**Fig. 7.**
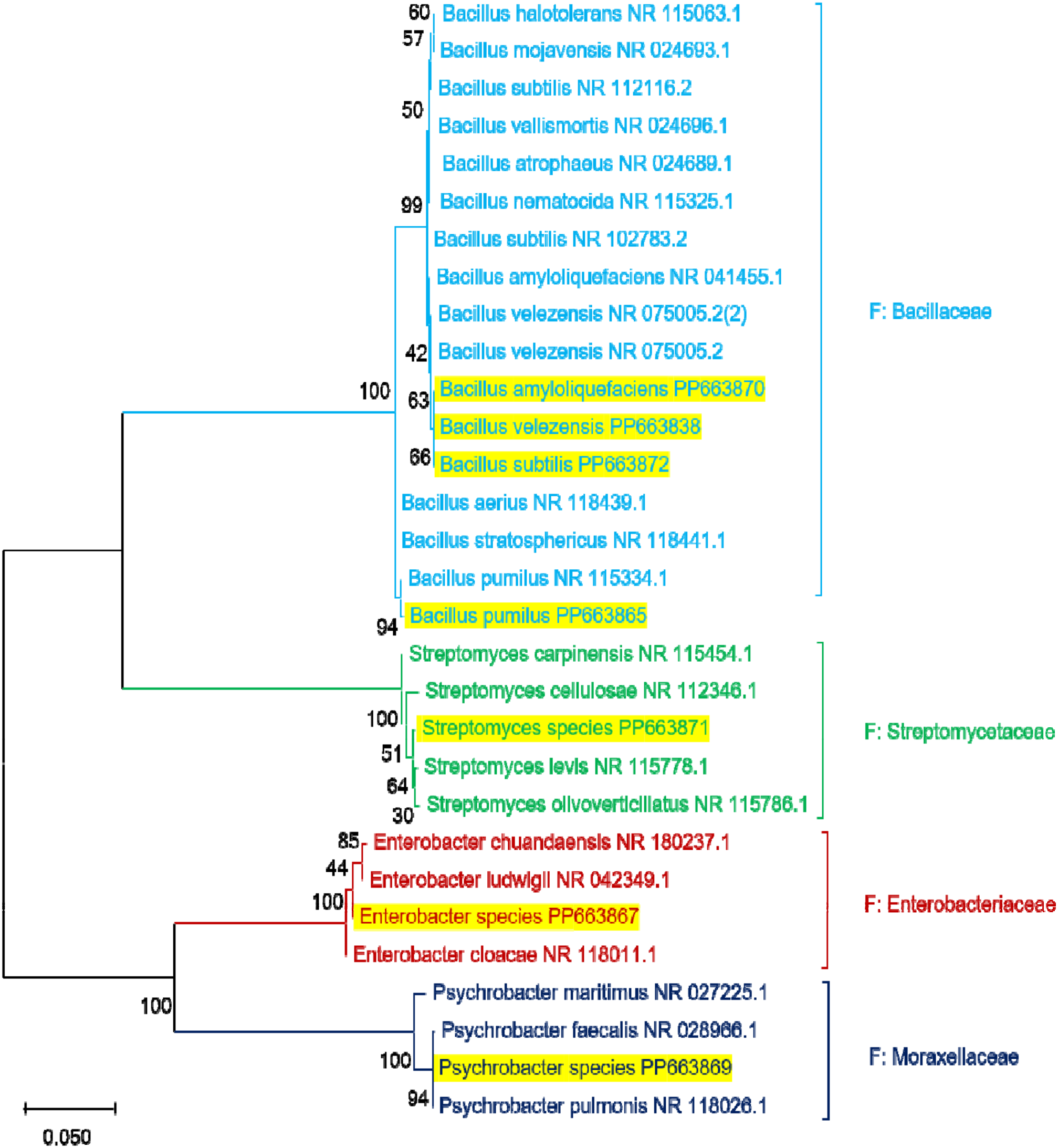
Maximum-likelihood phylogeny based on partial 16S rRNA sequences from the seven selected isolates (highlighted) and 24 NCBI RefSeq sequences. Sequences were aligned with ClustalW, and the tree was reconstructed in MEGA11 using the Kimura two-parameter model. Numbers at nodes are bootstrap percentages from 1,000 replicates; values below 50% are not shown. The scale bar represents 0.05 substitutions per site. Taxonomic labels for study isolates are provisional closest matches.

**Table 3.** Provisional taxonomic assignment of selected cultivable isolates based on partial 16S rRNA BLASTN similarity and phylogenetic placement. Species-level names indicate the closest reference match and require confirmation by higher-resolution genomic methods.

| **Strain Code** | **Closest 16S rRNA match** | **Size (bp)** | **Identity (%)** | **GenBank accession number** |
|---|---|---|---|---|
| EJ-JBB1 | Bacillus velezensis group | 1029 | 99.71 | PP663838 |
| EJ-JBB3 | Bacillus pumilus group | 1003 | 99.90 | PP663865 |
| EJ-JFB12 | Enterobacter sp. | 1016 | 99.51 | PP663867 |
| EJ-JSB4 | Psychrobacter sp. | 1015 | 99.80 | PP663869 |
| EJ-JBA2 | Bacillus amyloliquefaciens group | 953 | 99.69 | PP663870 |
| EJ-JRA4 | Bacillus subtilis group | 972 | 99.49 | PP663872 |
| EJ-JSA3 | Streptomyces sp. | 1015 | 99.70 | PP663871 |

### In vitro plant growth-promoting traits

#### Siderophore production

All seven selected isolates produced detectable siderophores, but activity varied markedly (Fig. 8). *Streptomyces sp.* EJ-JSA3 (69.5%) and *Enterobacter sp.* EJ-JFB12 (69.1%) had the highest siderophore-unit values, followed by *Psychrobacter sp.* EJ-JSB4 (61.5%). *Bacillus amyloliquefaciens* EJ-JBA2 showed the lowest value (4.5%).

**Fig. 8.**
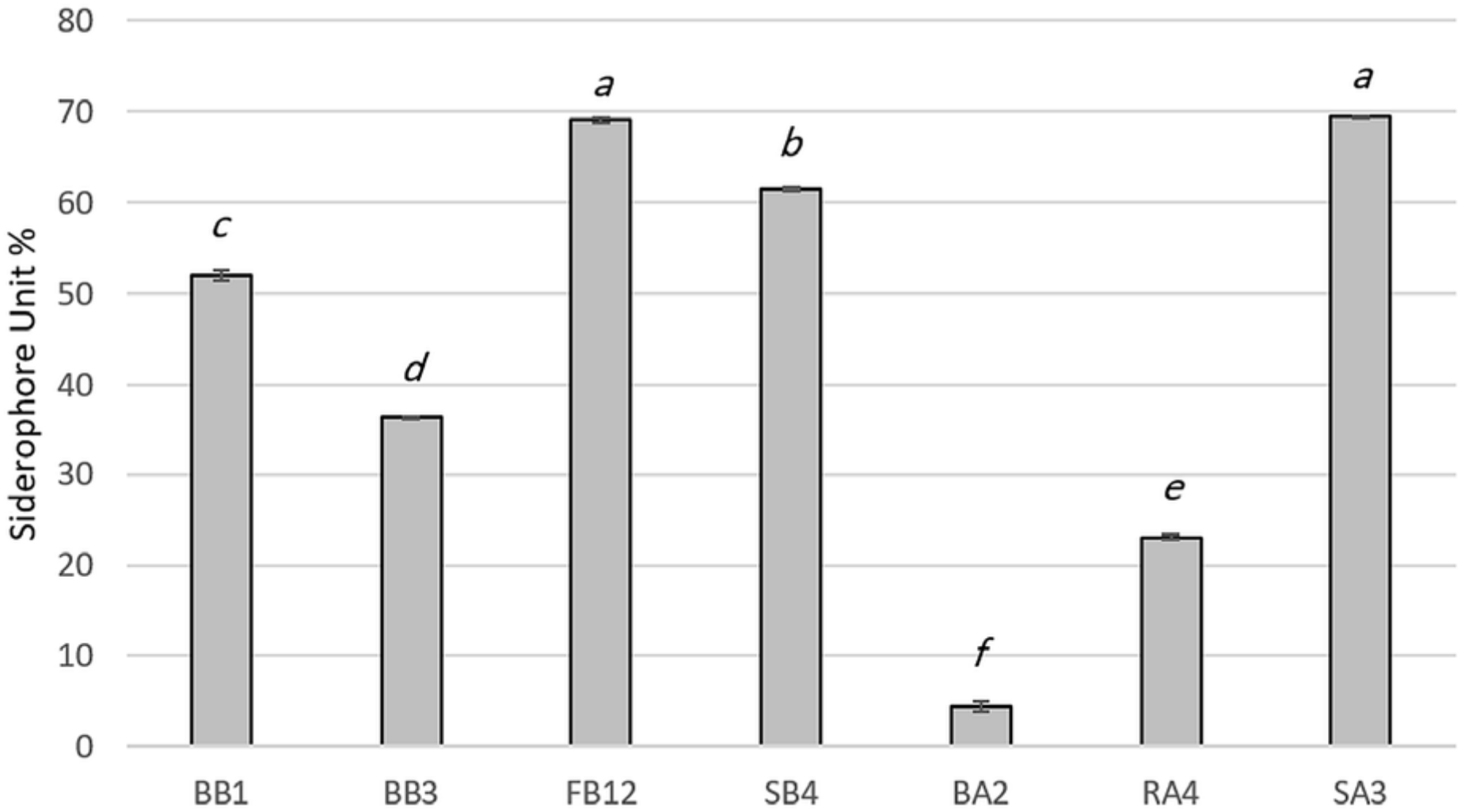
Siderophore production by the seven selected isolates. Bars show mean ± SD; different lowercase letters indicate significant differences among isolates by one-way ANOVA followed by Tukey’s test (p < 0.05). Each sample was performed in triplicates.

#### Indole-3-acetic acid production

All seven isolates produced detectable IAA when tryptophan was supplied, whereas five produced detectable IAA without added tryptophan (Fig. 9). *Enterobacter sp.* EJ-JFB12 produced substantially more IAA than the other isolates under both conditions (161.5 µg mL−1 with tryptophan and 133.5 µg mL−1 without tryptophan). The remaining isolates produced ≤21.5 µg mL−1. Thus, EJ-JFB12 was the only isolate with consistently high IAA production in this assay.

**Fig. 9.**
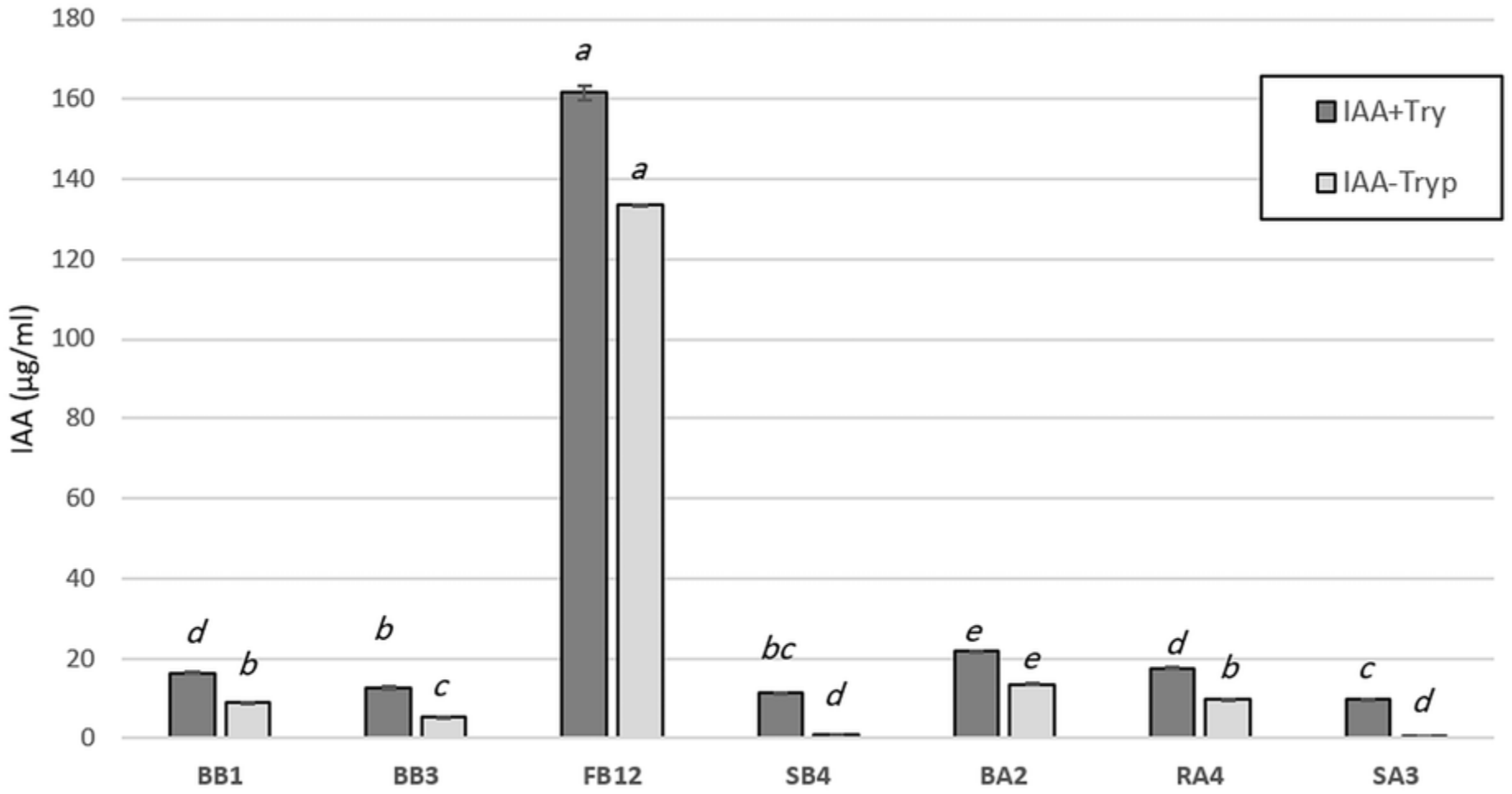
IAA concentration produced by the seven selected isolates with (+Tryp) or without (−Tryp) added L-tryptophan. Bars show mean ± SD. Within each tryptophan condition, different lowercase letters indicate significant differences among isolates by one-way ANOVA followed by Tukey’s test (p < 0.05). Each sample was performed in triplicates.

#### Phosphate solubilisation

All seven isolates released soluble phosphorus from tricalcium phosphate, but the magnitude varied (Fig. 10). *Enterobacter sp.* EJ-JFB12 (22.5 µg mL−1) and *Bacillus subtilis* EJ-JRA4 (approximately 22 µg mL−1) had the highest values, whereas *Psychrobacter sp.* EJ-JSB4 had the lowest (3.2 µg mL−1). Culture pH decreased for six isolates; EJ-JSB4 was the exception, indicating that acidification was associated with, but cannot by itself establish the mechanism of, phosphate solubilisation.

**Fig. 10.**
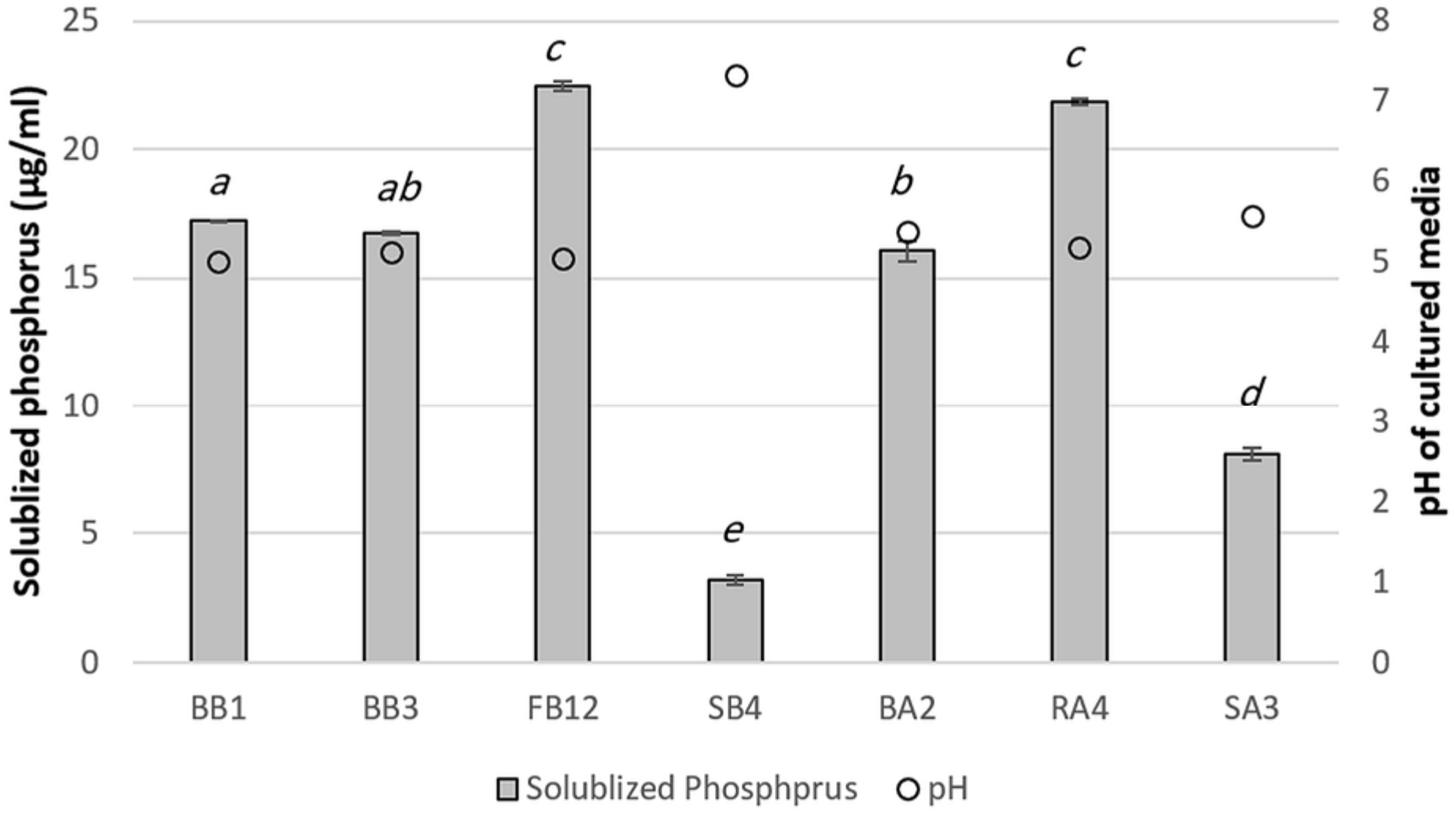
Soluble phosphorus concentration (bars, left axis) and final culture pH (open circles, right axis) after growth of the seven selected isolates in Pikovskaya broth. Bars show mean ± SD. Different lowercase letters indicate significant differences in soluble phosphorus among isolates by one-way ANOVA followed by Tukey’s test (p < 0.05). Each sample was performed in triplicates for the assessment of phosphate solubilization and measuring the pH.

## Discussion

This study combined compartment-level 16S rRNA profiling with culture-based screening to describe jojoba-associated bacterial communities and identify cultivable isolates with in vitro biocontrol and plant growth-promoting traits. The principal biological pattern was a clear contrast between the diverse, Proteobacteria-rich rhizosphere library and the tissue libraries, which were dominated by reads assigned to Cyanobacteria and *Calothrix*. The culture screen identified a smaller set of isolates with complementary activities, most notably *Enterobacter sp.* EJ-JFB12, *Bacillus subtilis* EJ-JRA4, and *Bacillus amyloliquefaciens* EJ-JBA2.

The higher richness and Shannon diversity observed in rhizosphere soil are consistent with the greater environmental heterogeneity and nutrient availability of root-associated soil (Fierer et al. 2007). The tissue-associated Cyanobacteria signal is unusual relative to many plant microbiome studies, in which Proteobacteria and Firmicutes are frequently prominent (Ma et al. 2013; Zheng et al. 2023). However, this pattern should not be interpreted as evidence that cyanobacteria promote jojoba drought tolerance. Plant chloroplast 16S rRNA can be co-amplified and classified within Cyanobacteria, and the present workflow did not experimentally verify the localisation or viability of the assigned taxa. The *Calothrix*- and *Symploca*-associated reads therefore warrant confirmation using chloroplast-blocking primers, taxon-specific PCR, microscopy, cultivation, or shotgun metagenomics before ecological conclusions are drawn.

The culture-dependent assays revealed pathogen-specific antagonism. EJ-JRA4 strongly inhibited *A. alternata* and *R. solani* despite having no detectable chitinase activity, suggesting that its in vitro antagonism may involve other mechanisms, such as lipopeptides, antibiotics, or competition; these mechanisms were not measured directly in this study (Harish et al. 2023; Pandey et al. 2023). EJ-JBA2 combined chitinase production with activity against all three fungi, whereas EJ-JFB12 showed the greatest inhibition of *F. oxysporum*. These results justify further mechanistic testing, but plate inhibition alone does not establish disease suppression in plants.

Among the plant growth-promoting assays, EJ-JFB12 was the most consistently active isolate, with high siderophore and IAA production and the greatest phosphate-solubilisation value. Comparable traits have been reported for other *Enterobacter* isolates (Costa and Loper 1994; Zhang et al. 2021; Zuluaga et al. 2023). Nevertheless, these measurements were obtained in defined media, and their agronomic relevance depends on rhizosphere competence, persistence, plant genotype, soil chemistry, environmental conditions, and biosafety. Because some *Enterobacter* lineages include opportunistic pathogens, strain-level genomic identification and safety assessment are essential before agricultural development.

PICRUSt2 predicted pathways associated broadly with siderophore biosynthesis, tryptophan metabolism, phosphate-related carbon metabolism, polyamine synthesis, and methionine metabolism. These predictions and the culture assays are not direct validations of one another. PICRUSt2 predictions were generated from community ASVs, whereas the phenotypic assays were performed on individually cultured isolates; the predicted pathways cannot be assigned to those isolates without genomic sequencing, and pathway presence does not demonstrate expression or activity. The apparent concordance should therefore be viewed only as a source of testable hypotheses rather than as evidence of causality or functional mechanism.

The partial 16S rRNA sequences supported genus-level placement of the seven selected isolates but did not provide definitive species resolution, especially for the *B. subtilis*, *B. amyloliquefaciens*, and *B. velezensis* groups. Whole-genome sequencing or multilocus analysis would strengthen taxonomic assignment and permit screening for plant-beneficial genes, antimicrobial-resistance determinants, virulence factors, and biosynthetic gene clusters. Likewise, sequencing biological replicates independently would allow statistically supported comparisons of community structure among compartments.

The combined culture-independent and culture-dependent approach was informative but subject to distinct biases. Amplicon sequencing is affected by primer choice, reference-database coverage, copy-number variation, and host-organelle amplification, while cultivation recovers only organisms able to grow under the selected media and incubation conditions. The two datasets therefore should be considered complementary rather than expected to match quantitatively.

The present data support prioritising selected isolates for further study, not immediate use as biofertilisers or biocontrol products. Greenhouse experiments should test inoculation effects on jojoba and agronomically relevant crops under well-watered and drought conditions, with pathogen-challenge treatments where appropriate. Promising candidates should then be evaluated in multi-site field trials that measure plant growth, disease severity, yield, persistence, ecological effects, and biosafety.

The results also motivate direct functional validation. Shotgun metagenomics or isolate whole-genome sequencing could confirm gene content; transcriptomics, targeted metabolomics, enzyme assays, and mutant or complementation studies would be needed to establish pathway activity and mechanism. Such work is necessary before linking predicted pathways or particular community members to drought tolerance.

## Limitations and future directions

The study was conducted at one location and one sampling time, and the sequencing dataset appears to contain one compartment-level library per tissue, limiting ecological generalisation and preventing inferential comparisons of community composition. The possible pooling of biological samples must be described explicitly. Short 16S rRNA amplicons provide limited species resolution and may include chloroplast-derived sequences; PICRUSt2 outputs are inferential; culture assays were conducted in vitro; and the independent replication of several assays requires clearer reporting. Future work should sequence biological replicates separately, use higher-resolution genomic methods, validate predicted functions directly, and test candidate isolates in greenhouse and field experiments.

## Conclusion

Jojoba rhizosphere soil and tissues contained distinct bacterial profiles, and the culture collection included isolates with measurable in vitro antagonistic and plant growth-promoting traits. *Enterobacter sp.* EJ-JFB12 was the strongest overall candidate across siderophore, IAA, and phosphate-solubilisation assays, while *Bacillus* isolates showed notable pathogen-specific antagonism. These findings provide candidates and hypotheses for further investigation. They do not demonstrate that cyanobacterial dominance or any predicted pathway contributes to jojoba drought resistance, nor do they establish field efficacy. Higher-resolution taxonomic identification, direct functional validation, biosafety assessment, and greenhouse and field trials are required before agricultural application.

## Acknowledgements

The authors thank the Missions Department of the Egyptian Ministry of Higher Education for financial support provided to Mustafa Elbakary and Saraya Co., Japan, for support through the jojoba-oil medical-track project.

